# Molecular mechanism of cyclomarin-sensing and transcriptional regulation by the mycobacterial proteostasis factor ClpC2

**DOI:** 10.64898/2026.12.22.776037

**Authors:** Ioanna Gkogka, Christoph Giese, Julius Rabl, Eilika Weber-Ban

## Abstract

The essential mycobacterial ClpC1P protease is a central proteostasis machine and a target of several antimycobacterial natural products, including cyclomarin A (CymA). ClpC2, a small partial homolog of the ClpC1 N-terminal domain, fulfills a dual role in the cellular response to CymA: it acts as a protective factor by sequestering CymA away from ClpC1, and as a transcriptional sensor that controls its own expression in response to CymA exposure. Here, we define the structural basis of this regulatory mechanism. Sedimentation-velocity analytical ultracentrifugation shows that ClpC2 exists in a monomer-dimer equilibrium in solution and stoichiometric analysis of operator complex formation is consistent with binding of a ClpC2 dimer to one operator duplex. Cryo-electron microscopy reveals a two-fold symmetric ClpC2 dimer in which the N-terminal domains and adjacent linker regions form the DNA-recognition module. Long N-terminal helices form the dimer interface above the duplex, whereas shorter helices engage the major groove and mediate both backbone and base-specific contacts. The ClpC1-like C-terminal domains are positioned away from the DNA, with the intervening linker traversing the CymA-binding surface identified in the previously determined CymA bound structure. This arrangement renders the operator-bound conformation of ClpC2 sterically incompatible with CymA occupancy. Together, our results reveal how ClpC2 couples operator recognition to ligand sensing and show that conformationally encoded mutual exclusion is the structural mechanism for CymA-induced relief of transcriptional autorepression.

## 1. Introduction

ATP-dependent proteolysis is a central component of bacterial proteostasis, coupling selective substrate recognition and unfolding to degradation within a compartmentalized protease^1,2^. In *Mycobacterium tuberculosis* (Mtb), this function is carried out in part by the essential ClpCP protease, in which the hexameric AAA+ unfoldase ClpC1 associates with the hetero-oligomeric ClpP1P2 proteolytic core. ClpC1 recognizes protein substrates and uses ATP hydrolysis to couple their unfolding to processive translocation through its central pore into the ClpP1P2 degradation chamber. Besides eliminating damaged proteins, the mycobacterial ClpCP protease controls the abundance of regulatory proteins and thereby contributes broadly to cellular homeostasis and stress adaptation^3–6^. The essentiality of ClpC1 and both ClpP subunits has also established this proteolytic machinery as an attractive target for antimycobacterial compounds^7–10^.

Several structurally diverse natural products exploit ClpC1 as their cellular target, including cyclomarins, ecumicin, lassomycin and rufomycins. These compounds bind to partially overlapping sites in the N-terminal domain (NTD) of ClpC1^11–17^, a substrate-receptor domain positioned above the AAA+ ATPase rings^18^. Cyclomarin A (CymA), a cyclic heptapeptide with potent antimycobacterial activity, binds this domain with nanomolar affinity^11^. Rather than inhibiting the ATPase directly, CymA perturbs the regulation and substrate selectivity of the ClpCP protease^19,20^. Biochemical and structural studies have shown that CymA shifts ClpC1 away from its low-activity resting state and promotes higher-order assemblies of active hexamers, thereby increasing proteolytic activity towards a range of substrates^20^. It has been suggested that the conserved hydrophobic receptor pocket targeted by such compounds normally participates in recognition of exposed hydrophobic regions of client proteins, providing a rationale for how cyclic peptide natural products can hijack the proteostasis machinery^21^.

Mycobacteria and many other actinobacteria additionally encode ClpC2, a small partial homolog of ClpC1 that lacks the ATPase machinery of ClpC1. ClpC2 comprises an N-terminal region absent from ClpC1 and a C-terminal domain homologous to the ClpC1 NTD^22^. The latter retains several ligand-recognition properties of ClpC1: ClpC2 binds CymA with low-nanomolar affinity^22^ and can also recognize other ligands or substrates engaging the corresponding surfaces of ClpC1^21–25^. Accordingly, ClpC2 has emerged as a safeguard of the Clp proteostasis system, capable of competing with ClpC1 for selected ligands and, importantly, of sequestering CymA away from its essential target^21,22^. CymA exposure triggers a pronounced accumulation of ClpC2, enabling the cellular concentration of this protective factor to rise sufficiently to buffer the antibiotic, while loss of ClpC2 sensitizes mycobacteria to CymA^22^.

Remarkably, ClpC2 combines its protective function with that of a transcriptional sensor. ClpC2 binds directly to its own promoter region and represses *clpC2* expression under unstressed conditions. A conserved pseudopalindromic operator sequence located immediately upstream of the *clpC2* coding region overlaps the predicted promoter elements, providing a direct means for transcriptional repression. Upon exposure to CymA, binding of ClpC2 to the operator is strongly impaired, repression is relieved and *clpC2* transcription increases dramatically, which in turn increases the cellular capacity to sequester CymA^22^.

How ClpC2 executes its transcriptional function has remained unresolved. Previous crystallographic studies provided structures of two isolated portions of the protein, a proteolytically generated N-terminal fragment comprising residues 4-72 that crystallized as a homodimer, and a recombinantly generated C-terminal domain bound to CymA. However, the available structures did not reveal the architecture of full-length ClpC2, the stoichiometry of the operator complex, the molecular basis for sequence-specific recognition of the operator, or how DNA binding is structurally coupled to CymA sensing.

Here, we combine biochemical analysis and cryo-electron microscopy (cryo-EM) to define the assembly and DNA-recognition mechanism of full-length Mtb ClpC2. We first establish the oligomeric equilibrium of ClpC2 in solution and show that *in vitro*, quantitative formation of the operator complex requires a slow, temperature-dependent assembly process that is differentially affected by DNA and CymA. Stoichiometric analysis supports binding of a ClpC2 dimer to the operator duplex. The cryo-EM structure of this complex reveals a DNA-binding architecture in which the N-terminal domains and adjoining linker regions, rather than the ClpC1-like C-terminal domains, form the principal DNA-recognition interface. The two ClpC2 protomers adopt a two-fold symmetric arrangement on the DNA duplex, with their long N-terminal helices forming the dimer interface above the DNA and sequence-recognition elements engaging the major groove. Comparison with the previously determined CymA-bound C-terminal domain further reveals that the structured linker adopted in the operator complex traverses the CymA-binding surface, providing a structural rationale for the incompatibility of simultaneous binding of DNA and CymA. These findings explain how the dual functions of ClpC2, as a protective factor for the essential Clp protease and as a transcriptional sensor controlling its own abundance, are integrated at the molecular level.

## 2. Results

### *Mycobacterium tuberculosis* ClpC2 exists in a concentration-dependent monomer-dimer equilibrium in solution

*M. tuberculosis* ClpC2 has a monomeric molecular weight of 26 kDa and was shown to form dimers^22^ and mixtures of high molecular weight species^25^ in solution *in vitro*. To obtain a well-defined ClpC2 preparation for structural studies, we optimized the purification procedure to retain the predominant low-molecular-weight ClpC2 population and exclude the high-molecular-weight species, resulting in a ClpC2 preparation that elutes as a single peak from size exclusion chromatography (Supplementary Fig. 1). However, ClpC2 eluted much earlier than expected for a globular dimer, making it difficult to assign the oligomeric state from the chromatographic behaviour alone.

We therefore characterized the ClpC2 preparation by sedimentation-velocity analytical ultracentrifugation (SV-AUC) to assess its oligomeric composition over a concentration range of 0.4-88.5 µM (Fig. 1A). The sedimentation coefficient distributions were dominated by two species with sedimentation coefficients (*s*_20,w_) of ∼3.0 S and ∼5.0 S, and apparent molecular masses of ∼30 and ∼60 kDa at low (<10 µM) or high (88.5 µM) initial ClpC2 concentration, respectively. With increasing ClpC2 concentration, the population of the smaller species decreased, that of the larger species increased, and a gradual increase of *s*_20,w_ was observed, consistent with a concentration-dependent monomer-dimer equilibrium. In addition, a minor species sedimenting at *s*_20,w_ of 6.6-7.7 S was detected at ClpC2 concentrations of 3-88.5 µM, but not at lower concentrations, likely because its signal approached the detection limit. Neither its sedimentation coefficient nor its relative abundance changed systematically with increasing ClpC2 concentration, suggesting that this minor species did not participate in the concentration-dependent equilibrium of the two predominant species.

**Figure 1.**
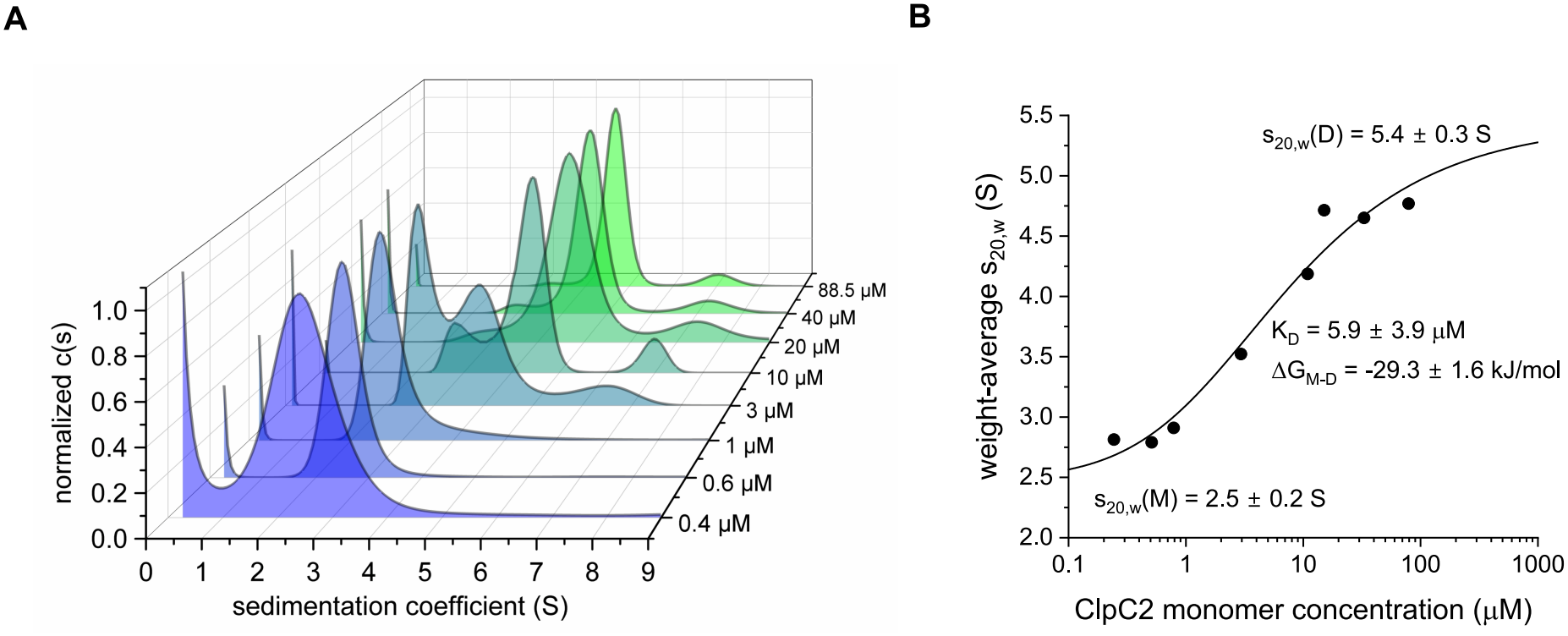
Analysis of ClpC2 oligomerization by sedimentation-velocity analytical ultracentrifugation. **(A)** Normalized sedimentation coefficient distributions *c* (s) obtained for initial ClpC2 concentrations ranging from 0.4-88.5 µM. **(B)** Weight-average sedimentation coefficients (*s*_20,w_) as a function of ClpC2 monomer concentration, obtained by integrating the sedimentation coefficient distributions in a range between 1 and ∼6 S. The solid line is the best-fit isotherm according to a monomer-dimer self-association model, resulting in best-fit estimates of K_D_ = 5.9 ± 3.9 μM, and sedimentation coefficients for monomeric and dimeric ClpC2 of *s*_20,w_(M) = 2.5 ± 0.2 S, and *s*_20,w_(D) = 5.4 ± 0.3 S, respectively. Data were recorded at 20 °C and pH 7.5 adjusted at 37 °C.

To quantify the self-association equilibrium, the sedimentation coefficient distributions were integrated between 1 and ∼6 S, thereby excluding the minor species centered around 7 S, to obtain corresponding weight-average sedimentation coefficients. Plotting these values as a function of ClpC2 monomer concentration yielded a concentration-dependent binding isotherm that was fitted according to a monomer-dimer self-association model (Fig. 1B). The fit returned a dissociation constant (K_D_) of 5.9 ± 3.9 μM and extrapolated sedimentation coefficients (*s*_20,w_) of 2.5 ± 0.2 S for the monomer (M), and 5.4 ± 0.3 S for the dimer (D). The corresponding standard free energy of association was ΔG_M-D_ = −29.3 ± 1.6 kJ/mol at 20 ^°^C.

These data show that the predominant low-molecular-weight ClpC2 population undergoes a concentration-dependent monomer/dimer equilibrium under the conditions used here.

### Establishing conditions for preparative ClpC2-operator complex formation

Previous work established that ClpC2 acts as a transcriptional repressor of its own expression by binding to a conserved operator sequence upstream of *clpC2*, and that this interaction is inhibited by CymA^22^. DNA binding was demonstrated by electrophoretic mobility shift assays (EMSAs) performed at low concentrations, using 0.5 nM fluorescently labelled operator DNA and 1-25 nM ClpC2^22^. To obtain sufficient amounts of the ClpC2-operator complex for structural studies, we attempted to scale these experiments to micromolar concentrations using near-stoichiometric ratios of protein and DNA.

Unexpectedly, incubation of 1 μM operator DNA with up to 6 μM ClpC2 at room temperature did not result in complex formation (Supplementary Fig. 2A), despite protein concentrations far above those required to shift the DNA under the previously established nanomolar conditions. Prolonged incubation at 20 °C did not appreciably increase the amount of bound DNA (Supplementary Fig. 2B). Because the SV-AUC analysis showed that the purified ClpC2 preparation was dominated by the concentration-dependent monomer-dimer population over this concentration range, the inefficient complex formation could not readily be attributed to the presence of large amounts of higher-molecular-weight protein assemblies. We next tested whether incubation at elevated temperature would facilitate formation of the complex. Incubation at 37 °C resulted in a progressive increase in DNA binding, with essentially quantitative complex formation achieved after approximately 3 hours (Fig. 2A).

**Figure 2.**
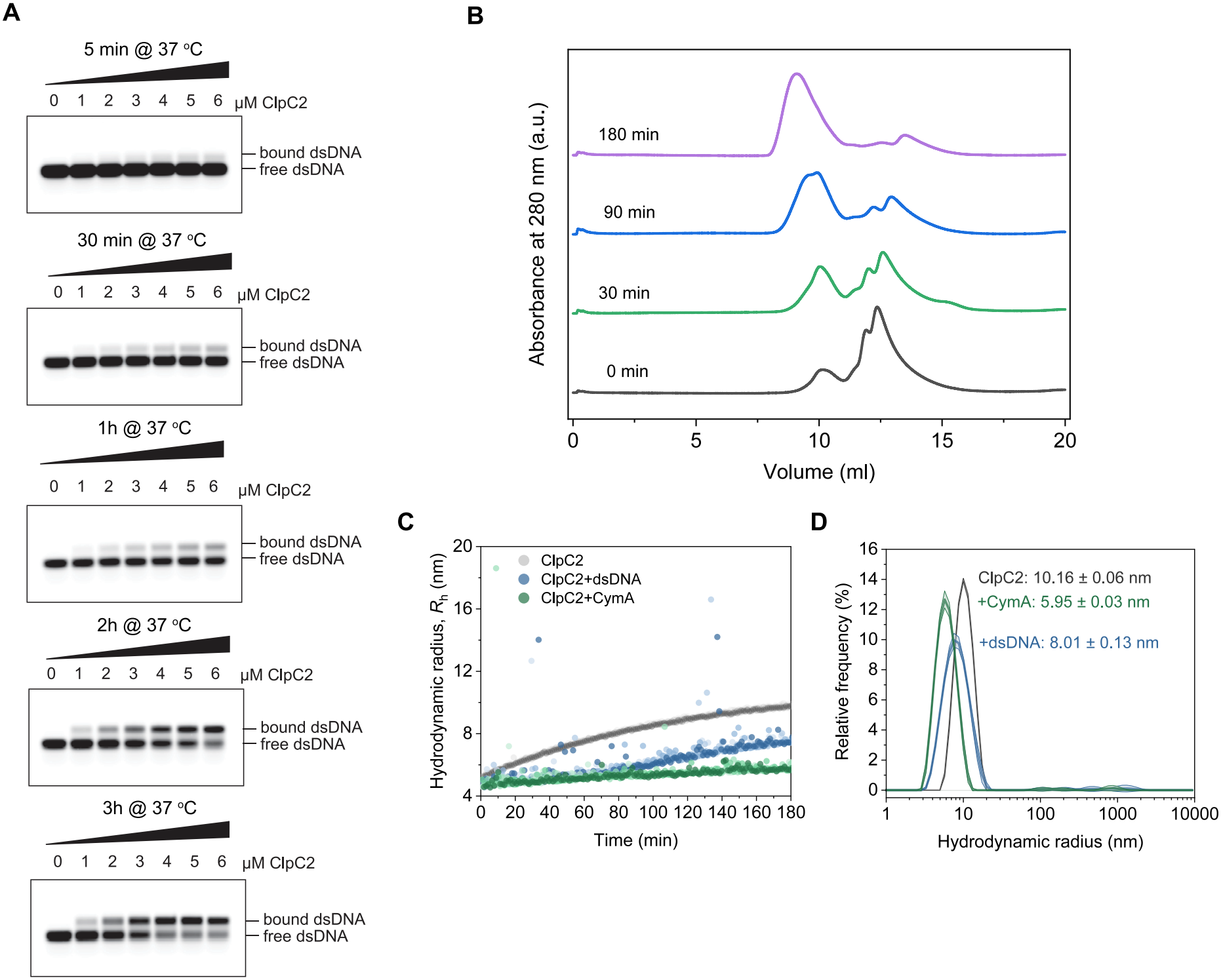
Time course of ClpC2/dsDNA complex formation and oligomerization upon incubation at 37 °C. **(A)** Progressive formation of the ClpC2/dsDNA complex was analysed with EMSA at different time points during incubation at 37 °C. ClpC2 was titrated against 1 μM fluorescently labelled 53 bp dsDNA. Data are representative of three independent experiments. **(B)** Analytical gel filtration chromatography runs on Superdex 200 Increase 10/300 GL (24 ml volume), monitoring the formation of high molecular weight ClpC2 assemblies with increasing incubation time at 37 °C. **(C)** Progression of the hydrodynamic radius of ClpC2 monitored by dynamic light scattering during incubation at 37 °C for 3h in the absence (grey) and presence of dsDNA (blue), or CymA (green). Four independent measurements are shown in different shades of the respective colour. **(D)** Particle size distributions (% relative frequency) determined by dynamic light scattering following the incubation time course shown in (C), measured at the final time point (3h, 37 °C) in absence or presence of dsDNA and CymA as indicated. Solid lines represent the mean size distribution (n = 4) and shaded areas the standard deviation across replicates. The hydrodynamic radii (mean ± SD) are indicated on the plot.

To determine whether incubation at 37 °C was accompanied by changes in the solution behaviour of ClpC2, samples containing ClpC2 only were incubated for 30, 90 and 180 min and subsequently analysed by size-exclusion chromatography. In addition to the low-molecular-weight ClpC2 population, higher-molecular-weight species progressively accumulated with increasing incubation time (Fig. 2B). We further monitored this process by time-resolved dynamic light scattering (DLS). In the absence of ligand, the apparent hydrodynamic radius of ClpC2 increased continuously over the 3-h incubation period (Fig. 2C). Operator DNA markedly altered this behaviour: the hydrodynamic radius remained comparatively stable during an initial lag phase of around 80 min before increasing at later time points. In contrast, in the presence of CymA the hydrodynamic radius remained largely unchanged throughout the incubation (Fig. 2C). Control experiments confirmed that the observed differences were not caused by the DMSO used to solubilize CymA (Supplementary Fig. 3).

At the end of the 3-h incubation, ClpC2 alone reached an apparent hydrodynamic radius of 10.16 ± 0.06 nm, compared with 8.01 ± 0.13 nm in the presence of operator DNA and 5.95 ± 0.03 nm in the presence of CymA (Fig. 2D). Together, these experiments show that incubation at 37 °C enables efficient preparative formation of the ClpC2-operator complex and is accompanied by time-dependent changes in the solution behaviour of ClpC2. Both operator DNA and CymA modify this behaviour, with DNA delaying and CymA largely suppressing the increase in hydrodynamic radius observed for ClpC2 alone.

### A ClpC2 dimer binds the operator DNA

To determine the stoichiometry of the ClpC2-operator complex, operator dsDNA was incubated with increasing amounts of ClpC2 for 3h at 37 °C under the conditions established for preparative complex formation, followed by analytical size-exclusion chromatography.

At a fixed DNA concentration, increasing the ClpC2 molar ratio progressively depleted the free DNA peak and increased the peak corresponding to the ClpC2-DNA complex (Fig. 3A). At higher protein concentrations, excess ClpC2 eluted separately as higher-molecular-weight species. A small residual free-DNA peak persisted even at the highest ClpC2 concentrations, suggesting that a minor fraction of the DNA preparation was not competent for complex formation under these conditions.

**Figure 3.**
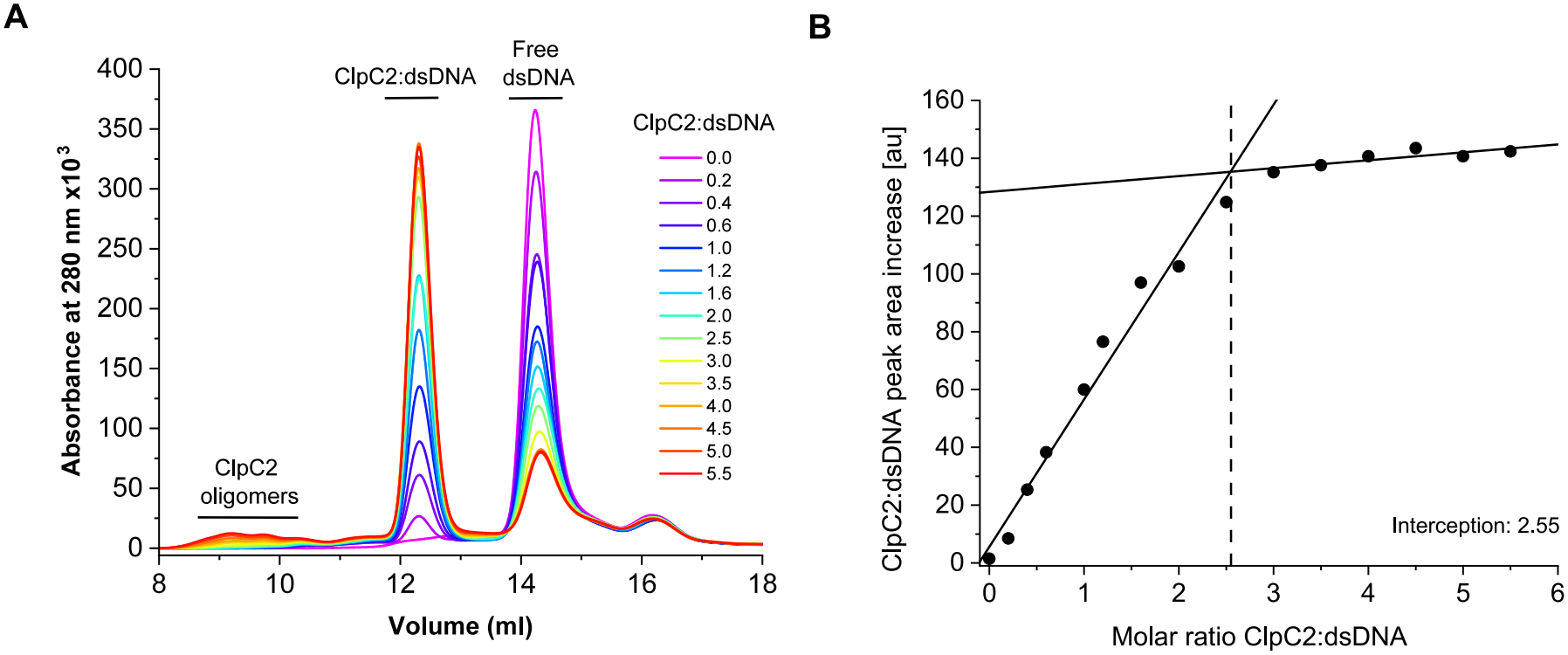
Stoichiometry of the ClpC2/dsDNA complex. **(A)** Titration of 32 bp operator dsDNA with ClpC2, analysed by analytical gel filtration chromatography. **(B)** The peak area corresponding to the ClpC2:dsDNA complex was determined. The peak area increase was plotted against the molar ratio of ClpC2:dsDNA. The stoichiometry determined at the equivalence point is shown in the graph. au, arbitrary units.

To estimate the binding stoichiometry, the increase in the ClpC2-DNA complex peak area was plotted as a function of the ClpC2 molar ratio (Fig. 3B). The resulting titration curve showed an equivalence point at a ratio of approximately 2.5 ClpC2 monomers per DNA duplex, most consistent with binding of a ClpC2 dimer to one operator DNA molecule. Thus, the preparatively formed operator complex is expected to contain two ClpC2 protomers per DNA duplex.

### Cryo-EM structure of ClpC2 in complex with its operator DNA

To define the molecular basis of operator recognition by ClpC2, we determined the structure of full-length *M. tuberculosis* ClpC2 bound to a 53-bp promoter DNA fragment containing the pseudopalindromic *clpC2* operator sequence (Fig. 4A). The complex was assembled under the preparative conditions established above by incubating ClpC2 and DNA for 3 h at 37 °C, followed by size-exclusion chromatography to isolate the ClpC2-DNA complex from unbound components (Supplementary Fig. 4). Initial cryo-EM datasets exhibited pronounced preferred particle orientation, but addition of 0.5% Tween-20 prior to vitrification improved the angular distribution and enabled three-dimensional reconstruction of the complex. The final reconstruction reached a global resolution of 3.9 Å and revealed a ClpC2 dimer bound to a single operator DNA duplex with two-fold rotational symmetry (Fig. 4B; Supplementary Figs. 5 and 6; Supplementary Table 1).

**Figure 4.**
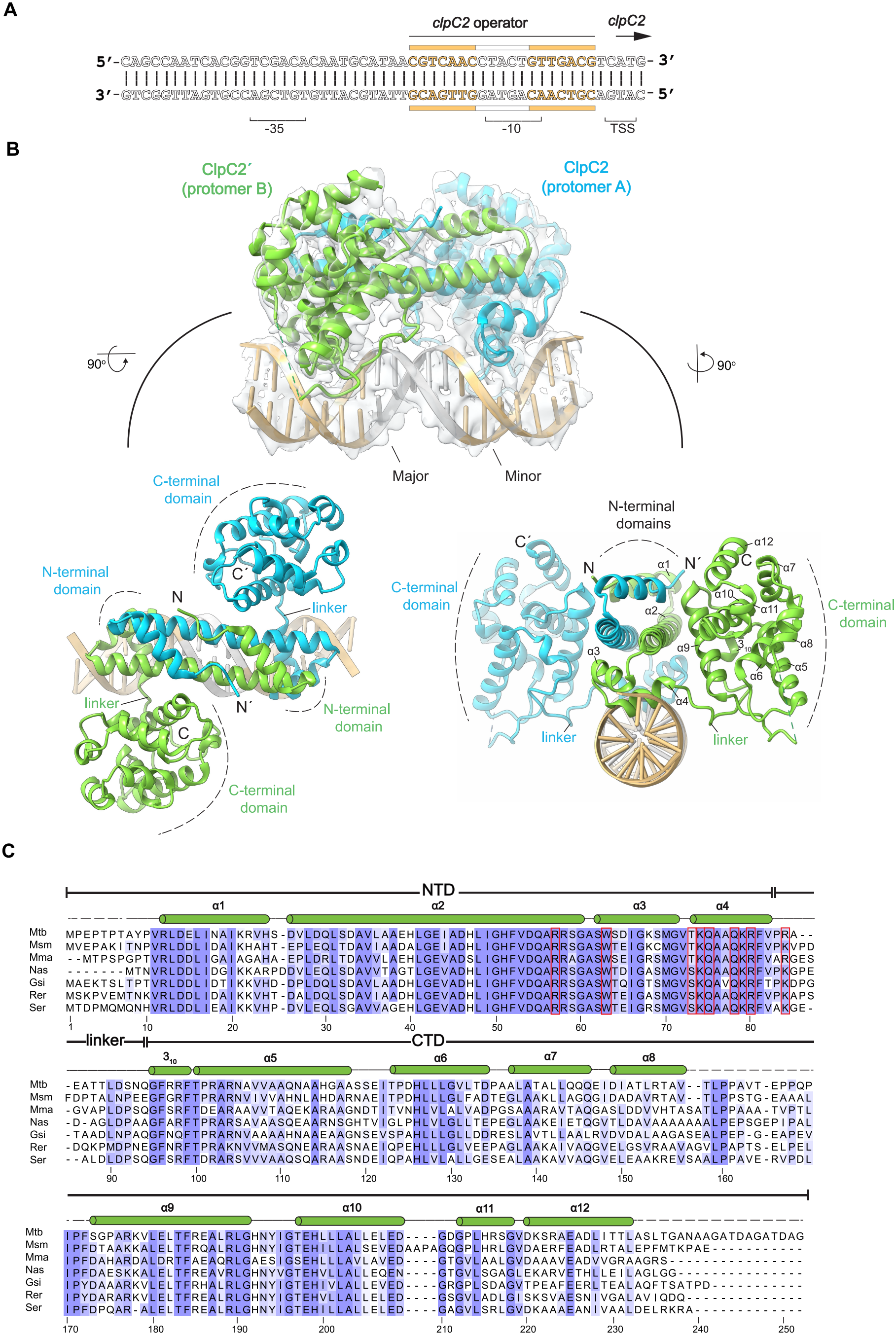
Cryo-EM structure of the ClpC2-dsDNA complex. **(A)** Sequence of the *M. tuberculosis clpC2* promoter. The ClpC2 pseudopalindromic operator site is indicated. The palindromic repeats are coloured in light orange. The −10/−35 regions, and the transcription start site (TSS) are indicated. **(B)** Cryo-EM reconstruction of the *M. tuberculosis* ClpC2-dimer/operator DNA complex at 3.9 Å resolution. The cryo-EM map is shown as a transparent isosurface, with the complex model in cartoon representation. The two protomers are coloured in light blue and light green. Different views of the ClpC2-dimer/operator DNA model are shown. The N-, C-terminal domains, and the interdomain linker are indicated. The helices of one of the two ClpC2 protomers are labelled. **(C)** Multiple sequence alignment of ClpC2 from *M. tuberculosis* (Mtb), *Mycobacterium smegmatis* (Msm), *Modestobacter marinus* (Mma), *Nocardia asteroides* (Nas), *Gordonia sihwensis* (Gsi), *Rhodococcus erythropolis* (Rer), and *Saccharopolyspora erythraea* (Ser). Identical or similar residues are highlighted in dark or light purple, respectively. The numbering below the alignment corresponds to the Mtb sequence. Residues involved in DNA binding are framed in red. The domain organization is indicated. A schematic representation of the secondary structure elements is shown. Regions not resolved in the structure are shown as dashed lines.

The structure reveals a striking architecture in which the DNA-bound dimer is organized around the N-terminal regions of the two ClpC2 protomers formed by helices α1-α4. Viewed along the DNA axis, the two large C-terminal domains form lateral lobes positioned on opposite sides of the complex, not contributing to dimer formation nor providing direct contacts to DNA. In contrast, the N-terminal regions come together centrally above the DNA duplex. A pair of elongated N-terminal helices (α2) run approximately parallel to the long axis of the DNA and pack against one another to form an extended dimerization interface directly above the operator. Shorter helical elements (α3-α4) project from this central assembly towards the DNA major groove. Thus, in the operator-bound state, the N-terminal region lies at the centre of both the protein-protein and protein-DNA interfaces, while the C-terminal domains are positioned away from the duplex.

The structure provides the first view of the architecture of a full-length ClpC2, in this case in the context of the operator complex. Within each protomer, the N-terminal helical domain comprises helices α1-α4 and is connected through an interdomain linker spanning residues 83-94 to the C-terminal ClpC1-NTD-like domain, which contains a short 3₁₀ helix followed by helices α5-α12 (Fig. 4B,C). The two protomers adopt closely related conformations and are arranged around the approximate dyad axis of the pseudopalindromic operator.

The N-terminal arrangement differs from that observed previously in the crystal structure of an isolated ClpC2 N-terminal fragment (PDB 8ADA)^22^, and interestingly the second protomer of the N-terminal domain dimer sterically clashes with the duplex as positioned in the DNA-bound structure (Supplementary Fig. 7C). Superposition of individual protomers nevertheless shows that the local helical architecture is largely preserved, whereas the relative packing of the N-terminal elements differs in the crystal structure versus the DNA-bound full-length complex (Supplementary Fig. 7A,B). Notably, the D46-R57 interaction previously inferred to contribute to the dimer interface^22^ is not present in the DNA-bound structure. Instead, R57 is repositioned towards the DNA and contributes to phosphate-backbone recognition. Because the earlier structure was obtained from a truncated N-terminal fragment in a crystal lattice, the structural differences do not in themselves establish a DNA-induced conformational transition. However, they demonstrate substantial conformational plasticity of the ClpC2 N-terminal region, and it also cannot be excluded that they represent a functionally relevant conformational change associated with the apo-state of ClpC2.

The asymmetric position of the operator within the 53-bp DNA fragment (Fig. 4A) provided an independent means of establishing the register of the protein relative to the DNA. In reconstructions obtained without imposing two-fold symmetry, ClpC2 density was located towards the end of the duplex containing the pseudopalindromic operator, consistent with sequence-specific binding at this site. The DNA density was less well resolved than the protein density (Supplementary Fig. 6A), likely reflecting conformational or rotational flexibility of the duplex. Nevertheless, the phosphate backbone and major and minor grooves could be traced, allowing the pseudopalindromic operator to be positioned with its two half-sites related by the two-fold symmetry of the ClpC2 dimer. Bases outside the operator core were not assigned in the final model.

### The N-terminal domain and interdomain linker mediate operator recognition

Operator recognition is mediated by residues within the N-terminal domain and the adjoining interdomain linker (Fig. 5). Each ClpC2 protomer engages one half-site of the pseudopalindromic operator, generating a symmetric interaction pattern across the two halves of the DNA sequence.

**Figure 5.**
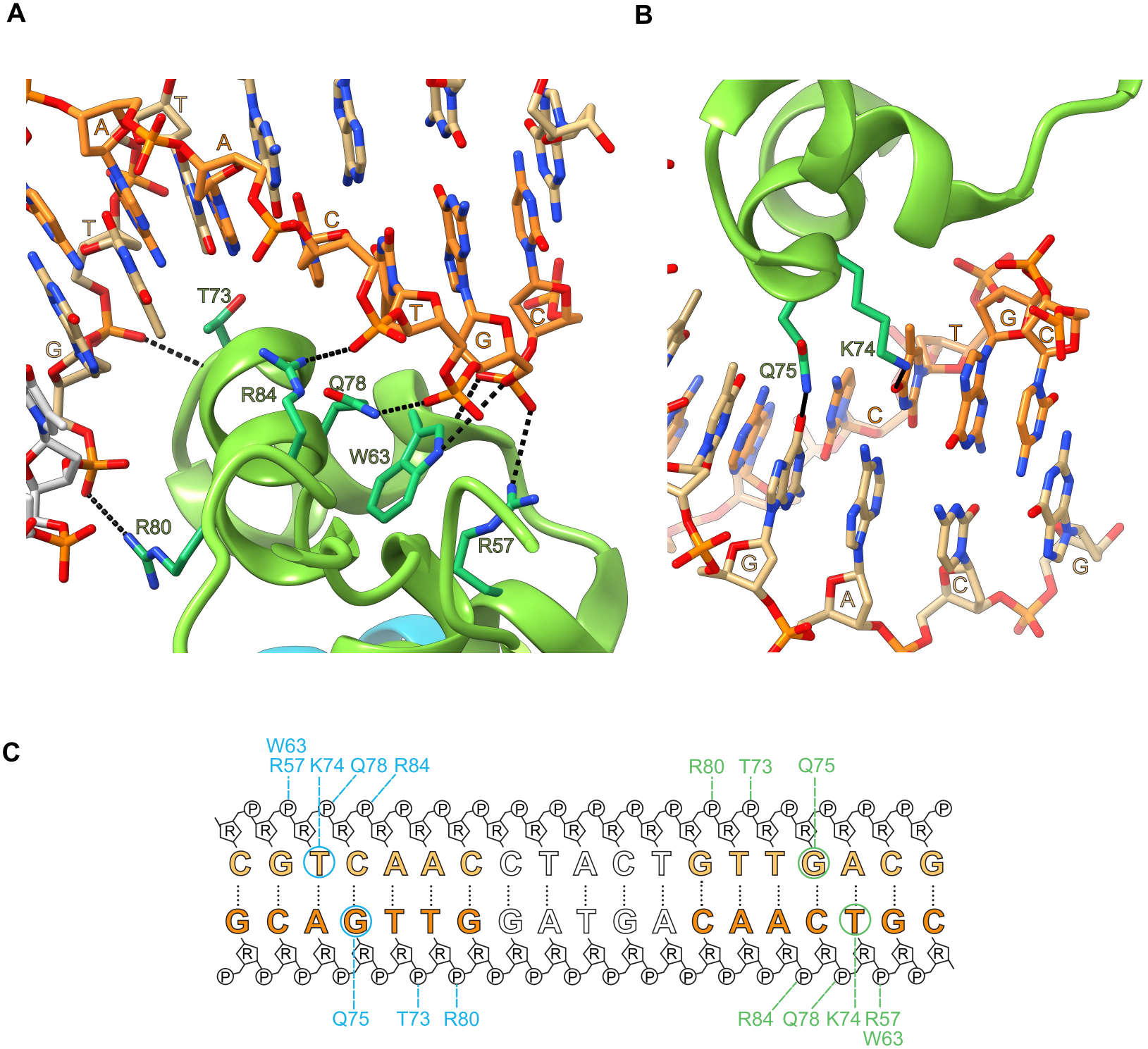
The NTD and linker region of ClpC2 contact the operator DNA. **(A)** Hydrogen bond interactions between ClpC2 and the operator DNA phosphate backbone are shown as black dashed lines. **(B)** Base-specific interactions mediated by residues K74, and Q75. Hydrogen bonds are shown as black dashed lines. **(C)** Schematic representation of the interactions between ClpC2 and DNA.

A network of contacts to the DNA phosphate backbone anchors the N-terminal regions to the duplex. These interactions involve R57 near the end of helix α2, W63 in helix α3, T73, Q78 and R80 within helix α4, and R84 in the interdomain linker (Fig. 5A,C, Supplementary Fig. 8B-D). Several of these residues are conserved among ClpC2 homologues from diverse actinobacterial species (Fig. 4C), consistent with a conserved mode of operator recognition.

Sequence specificity is provided by K74 and Q75, which project from helix α4 into the major groove and make base-specific contacts (Fig. 5B,C, Supplementary Fig. 8A). In one protomer, K74 contacts a thymine within one operator half-site, whereas Q75 interacts with a guanine on the opposite strand. The second protomer forms symmetry-related interactions with the corresponding bases in the second half-site of the pseudopalindrome. Thus, the two-fold symmetry of the ClpC2 dimer is matched to the approximate dyad symmetry of the operator sequence, allowing equivalent recognition elements from the two protomers to engage the two operator half-sites.

Collectively, these interactions reveal that ClpC2 employs an N-terminal DNA-recognition architecture that was not apparent from the previously determined structures of its isolated domains. The N-terminal region therefore serves a dual structural role in the operator complex, contributing both to dimer formation and to DNA recognition, while the interdomain linker further extends the DNA-contacting surface.

### Structural comparison reveals allosteric antagonism between CymA and operator DNA binding

Previous biochemical experiments showed that CymA strongly reduces binding of ClpC2 to its operator DNA^22^, but the structural basis of this antagonism remained unclear. To examine how CymA binding is related to the DNA-bound state, we superimposed the previously determined crystal structure of the CymA-bound ClpC2 C-terminal domain (PDB 8AD9) onto the corresponding domain of the ClpC2-DNA complex (Fig. 6A,B).

**Figure 6.**
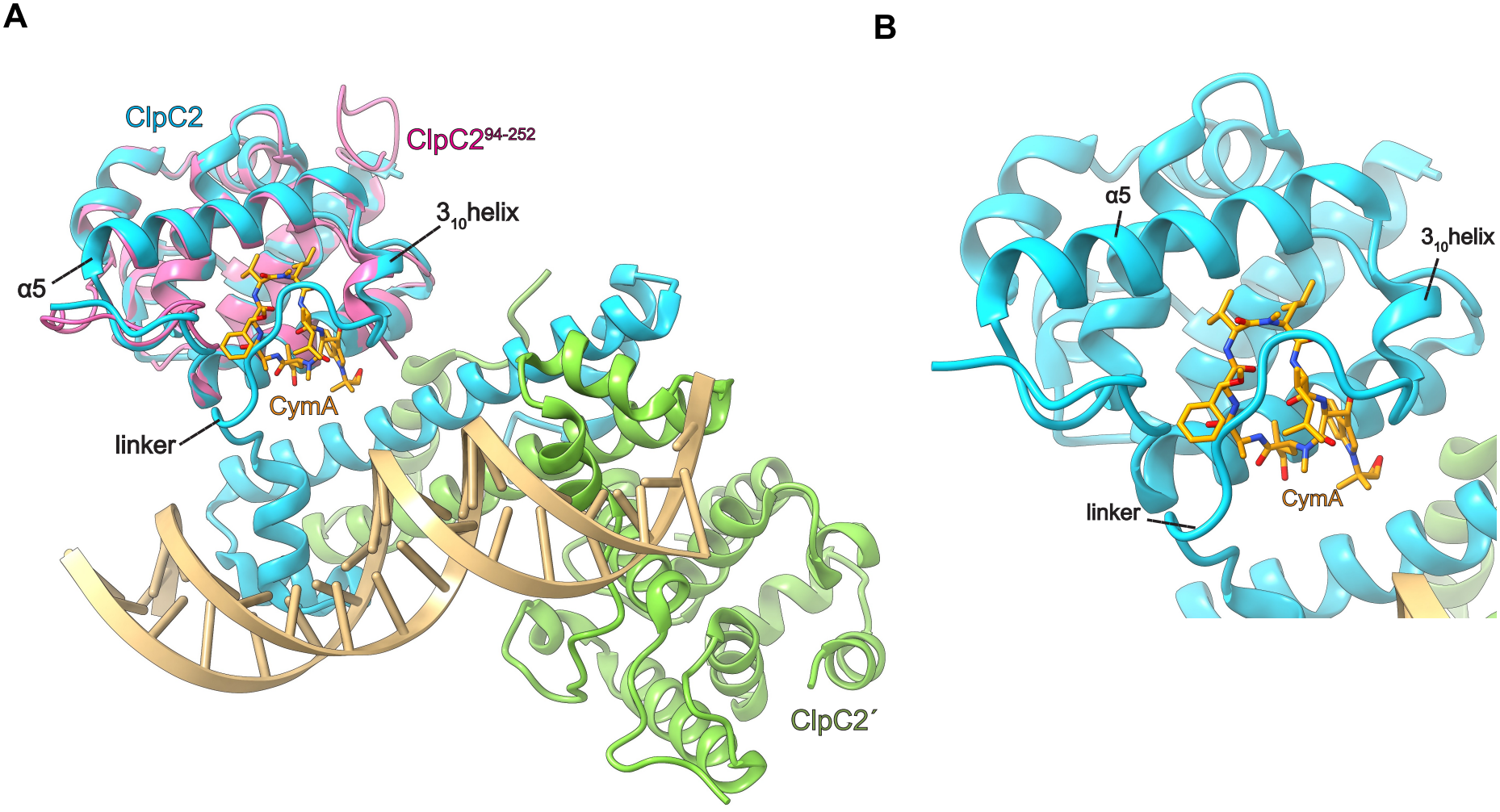
Competition mechanism between CymA and DNA. **(A)** Structural superposition of the CymA-bound ClpC2 C-terminal from the crystal structure (pink) [PDB ID: 8AD9], and the cryo-EM structure of the ClpC2-dsDNA complex (ClpC2 protomers in light blue and light green), based on the corresponding C-terminal domains (0.76 Å RMSD). The linker region (residues 83-94), which obstructs the CymA-binding site in the DNA-bound conformation, is indicated. **(B)** Close-up view of the CymA binding site within the superposition shown in (A).

The C-terminal domains adopt closely similar structures in the two states, superimposing with a root mean square deviation (RMSD) of 0.76 Å. Thus, operator binding does not require substantial remodeling of the C-terminal fold itself. Strikingly, however, the trajectory of the interdomain linker differs in a manner that directly affects accessibility of the CymA-binding pocket. In the DNA-bound complex, residues 83-94 traverse the surface of the C-terminal domain immediately adjacent to the crystallographically defined CymA-binding site (Fig. 6A,B). Superposition of CymA into this state places the ligand in direct steric conflict with the linker, indicating that the linker conformation adopted in the operator complex is incompatible with CymA occupancy.

Although the linker is less well resolved than the surrounding domains, its backbone can be continuously traced through the cryo-EM density in this region (Supplementary Fig. 9), supporting its placement across the CymA-binding surface. These observations provide a structural explanation for the previously observed^22^ inhibition of DNA binding by CymA. Rather than competing with operator DNA for the same binding surface, CymA binds to the C-terminal domain at a site spatially separated from the DNA-recognition interface, while its occupancy is incompatible with the linker arrangement adopted in the DNA-bound state. The structures therefore reveal a mechanism of allosteric antagonism between CymA binding and operator recognition by ClpC2.

## 3. Discussion

The essential mycobacterial ClpC1P protease is targeted by various cyclic peptide natural products that perturb its tightly regulated proteolytic activity, including CymA, ecumicin, lassomycin and rufomycin^11–17^. We previously showed that mycobacteria possess a dedicated protective response to CymA, allowing them to evade its antibiotic effect^22^. This response is mediated by ClpC2, a small ClpC1-related protein that acts both as a decoy, sequestering CymA away from ClpC1, and as a stress sensor that controls its own abundance through transcriptional autorepression^22^. However, the molecular basis of this dual role as protective factor and sensor of ClpC1-directed stress remained unknown. Our biochemical analyses, together with the structure of full-length ClpC2 bound to its operator DNA, now reveal the molecular mechanism of ClpC2 autoregulation and explain how ligand sensing is coupled to transcriptional control.

A notable observation made in the course of this work was the complex solution behaviour of recombinant ClpC2. Sedimentation-velocity analytical ultracentrifugation showed that the predominant low-molecular-weight population of our ClpC2 preparation undergoes a concentration-dependent monomer-dimer equilibrium with a dissociation constant in the low micromolar range. While a minor higher-sedimenting population is present, it behaves independently of this equilibrium. At the micromolar protein concentrations required for structural studies, efficient formation of the ClpC2-operator complex required prolonged incubation at 37 °C. Under these conditions, ClpC2 progressively forms higher-molecular-weight species, even though the defined operator complex itself contains only two ClpC2 protomers. Together with our previous observation that ClpC2 is present at only very low intracellular levels in the absence of CymA stress^22^, these findings argue against assigning a physiological role to the larger assemblies observed under preparative conditions. Rather, the most straightforward interpretation is that elevated temperature accelerates two parallel processes: access to a DNA-binding-competent ClpC2 state and concentration-dependent self-association into larger species. The latter may therefore represent an off-pathway consequence of the conformational plasticity of recombinant ClpC2 at the comparatively high concentrations required for structural work. ClpC2 does, however, accumulate to very high intracellular concentrations upon CymA exposure^22^, raising the possibility that higher-order assemblies could become relevant under strongly induced conditions. Notably, however, CymA suppressed the time-dependent increase in hydrodynamic radius associated with higher-order assembly in our *in vitro* DLS experiments. Likewise, rufomycin and pArg were also shown to destabilize ClpC2 oligomers^25^.

The behaviour of ClpC2 in the presence of DNA is consistent with our interpretation. The presence of operator DNA delays the increase in hydrodynamic radius observed for ClpC2 alone, producing an initial lag before larger species accumulate. One possibility is that DNA initially captures or stabilizes a discrete binding-competent population, thereby delaying competing self-association. Once the available operator DNA is occupied, the remaining protein can continue to access higher-order states. This model is compatible with the experimentally determined 2:1 protein:DNA stoichiometry and with the cryo-EM structure, but the present data do not establish whether the higher-order species lie on or off the pathway to DNA binding. Likewise, the failure to reproduce efficient binding simply by scaling the previously established nanomolar EMSA conditions to micromolar concentrations suggests that ClpC2 cannot be described as a simple two-state DNA-binding system under preparative conditions. Slow interconversion between conformational states provides one plausible explanation, although defining the underlying kinetic landscape will require experiments specifically designed to address this question.

The cryo-EM structure of the ClpC2 dimer bound to the operator DNA provides the first structure of full-length ClpC2 and reveals the organization of the ClpC2 dimer in context of operator binding. Dimeric ClpC2 is organized around the N-terminal regions of the two protomers. Long N-terminal helices associate above the duplex to generate the central dimer interface, running approximately parallel to the DNA axis, while shorter helices engage the major groove and mediate both backbone and base-specific contacts. The adjacent linker region connecting the N-terminal domain to the ClpC1-like C-terminal domain also contributes to DNA binding. Meanwhile the C-terminal domains form lateral lobes positioned away from the DNA. This architecture places the N-terminal region at the center of both dimerization and operator recognition and identifies a function for this ClpC2-specific region, whereas the ClpC1-homologous C-terminal domain remains spatially separated from the DNA. This division of labour is consistent with the properties of ClpC1 itself, whose N-terminal domain does not exhibit sequence-specific DNA binding.

The correspondence between protein and DNA symmetry provides a structural basis for recognition of the pseudopalindromic operator. Each protomer engages one operator half-site, with a network of contacts to the phosphate backbone positioning the recognition element in the major groove. K74 and Q75 provide base-specific contacts, whereas R57, W63, T73, Q78, R80 and R84 contribute to backbone recognition.

This interaction pattern also revises our earlier interpretation of the role of residue R57 based on mutational analysis^22^. In the crystal structure of an isolated N-terminal ClpC2 fragment (PDB 8ADA), R57 formed part of a D46-R57 interaction across the crystallographic dimer interface, and the altered behaviour of an R57A variant was therefore interpreted as evidence for a role in dimerization. In the full-length DNA-bound structure, this interaction is absent and R57 instead contributes directly to the DNA phosphate-backbone interface.

Comparison of the two structures further reveals a striking rearrangement of the N-terminal helices (Supplementary Fig. 7). Although the local helical architecture is retained, contacts formed intramolecularly between helices within a protomer in one conformation are replaced by closely related intermolecular contacts across the dimer interface in the other, reminiscent of a domain-swapping mechanism. Importantly, the relative orientation of the two protomers in the crystallographic dimer of the isolated N-terminal fragment is incompatible with the DNA-bound complex, as one protomer would sterically clash with the DNA duplex. This raises the possibility that the alternative N-terminal arrangements represent conformational states with different competence for operator binding, with rearrangement of the helical interface acting as a switch between DNA-binding-incompetent and DNA-binding-competent dimers. Such a reorganization would require disruption of one set of helix-helix contacts and formation of another, and could therefore involve an appreciable activation energy barrier. This provides an attractive possible explanation for the slow acquisition of DNA-binding competence observed under preparative conditions and for its acceleration at 37 °C. However, because the alternative arrangement was observed only for an isolated N-terminal fragment within a crystal lattice, it cannot be assigned to the apo state of full-length ClpC2 in solution. The structural difference therefore demonstrates the conformational adaptability of the N-terminal region, but does not by itself establish a DNA-induced transition between two defined physiological states. Determining the architecture of full-length ClpC2 in the absence of DNA will be necessary to resolve this question.

Comparison of the DNA-bound structure with the previously determined CymA-bound C-terminal domain structure (PDB 8AD9) provides direct mechanistic insight into CymA-responsive regulation. Strikingly, the C-terminal domain itself changes very little, the two structures superimposing with an RMSD of 0.76 Å. The crucial difference is found in the trajectory of the interdomain linker. In the operator-bound complex, residues 83-94 cross the surface of the C-terminal domain and occupy the region of the CymA-binding pocket. The linker backbone is supported by cryo-EM density, and superposition of CymA onto the DNA-bound structure produces a direct steric incompatibility. Thus, DNA and CymA bind spatially distinct regions of ClpC2, but the architecture adopted for operator recognition is incompatible with occupation of the C-terminal ligand-binding pocket, providing an explanation for the inhibitory role of CymA in DNA-binding reported in our previous study^22^. In the DNA-bound state, the N-terminal domains and linker are arranged to recognize the operator, while the linker simultaneously occludes the CymA-binding pocket. Conversely, occupation of this pocket by CymA must preclude the linker arrangement observed in the operator complex and thereby disfavour the DNA-binding state.

Together, our findings establish the structural basis of ClpC2-mediated transcriptional autorepression and explain how ligand sensing at the C-terminal domain is communicated to a spatially distinct DNA-binding interface formed by the N-terminal region.

## 4. Materials and methods

### Protein production and purification

Untagged *M. tuberculosis* ClpC2 WT was expressed from an isopropyl-β-D-thiogalactopyranoside (IPTG)-inducible T7 promoter (p7XC3H vector). The plasmid was transformed into *E. coli* Rosetta (DE3) cells (Invitrogen), and recombinant cells were grown with shaking at 37 °C in LB medium with kanamycin (50 mg/L) and chloramphenicol (34 mg/L) to an OD_600_ of 0.6-0.8. Protein production was induced with 0.5 mM IPTG, and cells were further incubated at 20 °C overnight. Cells were harvested by centrifugation (5000g, 12 min, 4 °C) and stored at −20 °C until further use. Frozen cell pellets were resuspended in lysis buffer (50 mM HEPES-KOH pH 7.5, 100 mM KCl, 2mM EDTA, 5 mM MgCl_2_, 10% glycerol) supplemented with 1 mM phenylmethylsulfonyl fluoride (Roche), deoxyribonuclease I (15 U/ml; Roche) and cOmplete EDTA-free protease inhibitor cocktail (Roche) and lysed by passing the suspension two times through a microfluidizer (Microfluidics M110-L, 11,000-psi chamber pressure). The lysate was cleared by centrifugation (47800g, 1h, 4 °C), and the supernatant was subsequently loaded onto a Fast Flow Q anion exchange column (Cytiva) and purified using a salt gradient of 0.1-1 M KCl. Fractions containing ClpC2 were pooled and precipitated by adding (NH_4_)_2_SO_4_ to 40% saturation. The protein was pelleted at 47800g for 15 min and resuspended in low salt buffer (50 mM HEPES-KOH pH 7.5, 100 mM KCl, 2mM EDTA, 10% glycerol). The resuspended sample was dialyzed overnight in low salt buffer. ClpC2 was further purified by anion exchange chromatography (Source Q column, Cytiva) using a salt gradient of 0.1-1 M KCl. Early eluting ClpC2 fractions were pooled and precipitated by adding (NH_4_)_2_SO_4_ to 30% saturation and then solubilized and dialyzed into 50 mM HEPES-KOH pH 7.5, 150 mM KCl, 10% glycerol. Soluble ClpC2 was subjected to a MonoQ anion exchange column (Cytiva) and purified using a salt gradient of 0.1-1 M KCl followed by (NH_4_)_2_SO_4_ precipitation (40% saturation). ClpC2 was resuspended, dialyzed into 50 mM HEPES-KOH pH 7.5, 150 mM KCl, 10% glycerol and loaded onto a HiLoad Superdex 200 26/600 column (Cytiva) in 20 mM Tris-HCl pH 7.5 (37 °C), 150 mM KCl. ClpC2 eluted as a single peak and migrated as single band on sodium dodecyl sulfate-polyacrylamide gel electrophoresis (SDS-PAGE) gels (Supplementary Fig. 1). Fractions containing ClpC2 were pooled, concentrated using Amicon centrifugal filters (Merck Millipore), aliquoted, flash frozen in liquid nitrogen and stored at −80 °C until further use.

### Determination of protein concentrations

Protein concentrations of purified proteins were determined by measuring absorbance at 280 nm. Molar extinction coefficients and expected protein molecular weights were estimated based on amino acid sequences using the ExPASy ProtParam tool^26^: ε_280nm_ (WT Mtb ClpC2): 8480 M^−1^ cm^−1^. Expected molecular weights: WT Mtb ClpC2: 26 kDa.

### Analytical ultracentrifugation

To assess the oligomeric state of ClpC2, sedimentation velocity analytical ultracentrifugation experiments were performed at 20 °C in an Optima XL-A analytical ultracentrifuge (Beckman Coulter, USA) using analytical cells containing double-sector 12-mm charcoal-filled Epon centerpieces and quartz windows. Samples with different initial protein concentrations (400 μl) and reference buffer (420 μl) were equilibrated at 20 °C for 5 hours before acceleration to 50,000 rpm. Radial scans of the cells were performed by measuring absorbance at 230 or 280 nm (depending on the initial protein concentration), with a single acquisition in continuous mode and a step size of 0.003 cm. Data were analyzed in SEDFIT according to a continuous sedimentation coefficient distribution model [c (s)]^27^ with frictional ratio, meniscus, and baseline as fitting parameters. Calculated sedimentation coefficient distributions were normalized using GUSSI^28^. Molar ClpC2 monomer concentrations were calculated by dividing the total experimental ClpC2 concentration (in signal units, obtained from integration of the respective sedimentation coefficient distribution in the range of 1 to ∼6 S) by the respective molar extinction coefficient, ε_230_ = 97734 M^−1^ 1.2cm^−1^ or ε_280_ = 10176 M^−1^ 1.2cm^−1^. The ClpC2 self-association isotherm was fitted according to a monomer-dimer equilibrium using the equation

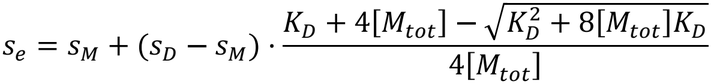

where *s*_e_ is the experimental weight-average sedimentation coefficient, *s*_M_ and *s*_D_ are the weight-average sedimentation coefficients of monomeric and dimeric ClpC2, *K*_D_ is the dissociation constant and [M_tot_] the total ClpC2 monomer concentration.

Values for buffer density (ρ), buffer viscosity (η), and partial specific volume (v̅) of ClpC2 based on amino acid sequence were calculated using SEDNTERP^29^ to: ρ = 1.00593 g/ml, η = 1.0048 cP, v̅ = 0.7358 ml/g. Protein dilutions were prepared in 20 mM Tris-HCl pH 7.5 (37 °C), 150 mM KCl.

### Analytical size exclusion chromatography (SEC)

ClpC2 oligomerization was monitored by analytical size exclusion chromatography at room temperature using an Ӓkta pure chromatography system (Cytiva). 100 uM ClpC2 was incubated at 37 °C or room temperature prior to loading onto a Superdex 200 Increase 10/300 GL column (Cytiva) pre-equilibrated with gel filtration buffer [20 mM Tris-HCl pH 7.5 (37 °C), 150 mM KCl] running with a flow rate of 0.4 ml/min. Chromatograms were recorded at 280 nm.

### Dynamic light scattering (DLS)

Dynamic light scattering was performed using a Prometheus Panta (NanoTemper) instrument and Prometheus standard capillaries (NanoTemper). Measurements at 37 °C were performed using 19.2 μM ClpC2 in 20 mM Tris-HCl pH 7.5 (37 °C), 150 mM KCl in the presence or absence of dsDNA (4.8 μM) or CymA (25 μM). Control samples were prepared containing the same percentage of DMSO (0.25%) as the CymA samples. To follow the changes in particle size over the course of incubation, capillaries were scanned every minute for 3 hours at 37 °C, and the cumulant-derived hydrodynamic radius was monitored throughout the incubation. At the end of the incubation time course, particle size distributions were determined from 10 accumulated scans per capillary, and the hydrodynamic radii were obtained from the peak positions using the Prometheus Panta Analysis software (version 1.11). Each condition was measured in at least three independent capillaries.

### Analytical gel filtration experiments for determining the ClpC2-to-dsDNA stoichiometry

Samples containing a constant concentration (10 μM) of the 32 bp double-stranded DNA (dsDNA) (Supplementary Table 2) and increasing amounts of ClpC2 (0. 2, 4, 6, 10, 12, 14, 16, 20, 25, 30, 35, 40, 45, 50, 55 μM) were prepared in 20 mM Tris-HCl pH 7.5 (37 °C), 150 mM KCl and incubated for 3h at 37 °C prior to loading onto a Superdex 200 Increase 10/300 GL column (Cytiva) connected to a high-performance liquid chromatography system (Agilent Technologies, 11 Series) pre-equilibrated with gel filtration buffer (50 mM HEPES-KOH pH 7.5, 50 mM KCl, 10 mM MgCl_2_) running with a flow rate of 0.4 ml/min. Chromatograms were recorded at 280 nm. The peak area corresponding to the ClpC2:dsDNA complex was determined using OriginPro 2025. The peak area increase was plotted against the respective molar ratios of ClpC2:dsDNA. The pre- and post-saturation data points, defined by the first nine and the last six measurements, respectively, were fitted by linear regression, and the ClpC2-to-dsDNA stoichiometry was determined from the intersection of the linear regression curves.

### Electrophoretic mobility shift assay

Lyophilized unlabelled and 6-carboxyfluorescein (FAM)-labelled DNA oligonucleotides (Microsynth) were resuspended in water or 10 mM HEPES-KOH pH 7.8, respectively. The DNA concentration was determined by measuring absorbance at 260 nm. To prepare 53 bp double-stranded DNA, complementary DNA oligonucleotides (Supplementary Table 2) were mixed at equimolar concentrations and then hybridized in presence of annealing buffer (10 mM HEPES-KOH pH 7.8, 20 mM KCl) by heating to 95 °C for 10 min, followed by cooling to 25 °C by reducing the temperature by 1 °C every minute. The double-stranded DNA oligonucleotides were frozen and stored at −20 °C until further use.

DNA-binding reactions were performed by mixing ClpC2 (0-6 uM) with 1 uM double-stranded DNA in binding buffer (5 mM HEPES-KOH pH 7.8, 30 mM KCl, 2.5% Ficoll 400 K, 1% glycerol) and incubating up to 3h at 37 °C to allow for complex formation. Control experiments were performed at 20 °C. Electrophoresis was performed in 0.5x Tris-boric acid (TB) buffer at 200V for 10 min at room temperature. Following electrophoresis, the gels were imaged using a Sapphire Biomolecular Scanner (Azure Biosystems).

### Single-particle cryo-EM sample preparation and data collection

Lyophilized unlabelled DNA oligonucleotides (Microsynth) were resuspended in water. The DNA concentration was determined by measuring absorbance at 260 nm. To prepare the 53 bp dsDNA (Supplementary Table 2), complementary DNA oligonucleotides were mixed at equimolar concentrations and then hybridized in presence of annealing buffer [10 mM Tris-HCl pH 7.8 (RT), 20 mM KCl] by heating to 95 °C for 10 min, followed by cooling to 25 °C by reducing the temperature by 1 °C every minute. The double-stranded DNA was frozen and stored at −20 °C until further use.

ClpC2/dsDNA complex was prepared by mixing ClpC2 (57.7 μM) and the 53 bp dsDNA (14.4 μM) in a reaction buffer [20 mM Tris-HCl pH 7.5 (37 °C), 150 mM KCl]. To reduce sample heterogeneity, the protein-DNA complex was purified by size-exclusion chromatography (Supplementary Fig. 4). The sample was incubated for 3h at 37 °C prior to loading onto a Superdex 200 Increase 10/300 GL column (Cytiva) pre-equilibrated with gel filtration buffer (50 mM HEPES-KOH pH 7.5, 50 mM KCl, 10 mM MgCl_2_). Fractions containing the complex were pooled and concentrated using Amicon centrifugal filters to ∼2.7 mg/ml. Prior to vitrification, 0.5% Tween-20 was added to the sample.

The sample (4 ul) was applied to UltrAuFoil R 1.2/1.3 Au 300 mesh grids and glow discharged (30 s at 25 mA) prior to use. After incubation for 10 s, the grids were blotted for 4 s, and the sample was vitrified in a liquid ethane/propane mixture using a Vitrobot Mark IV (Thermo Fischer Scientific) at 4 °C and 95% humidity. CryoEM data were acquired on a Titan Krios transmission electron microscope (Thermo Fischer Scientific) operated at 300 kV and equipped with a GIF-Quantum energy filter (Gatan) and a Gatan K3 direct electron detector operated in counting super-resolution mode using a slit width of 20 eV. Data were acquired at x130,000 magnification resulting in a pixel size of 0.65 Å using the EPU software (Thermo Fischer Scientific). Images were recorded with a cumulative electron dose of 70 e^−^/Å^2^ at a dose rate of 7.81 e^−^/px/s, and a nominal defocus range from −0.5 and −2.5 μm (with 0.2 μm increments).

### Single particle cryo-EM data processing

All processing steps were performed in cryoSPARC^30^. Following motion correction, contrast transfer function estimation, and removal of poor-quality micrographs, 7740 micrographs were selected. Particles were picked from the selected denoised micrographs with the blob picker (elliptical blob, 70-90 Å blob diameter range). A total of 5,246,775 particles were extracted with a box size of 300 pixels without binning. The picked particles were subjected to 2 rounds of 2D classification. The first round of 2D classification retained 1,409,227 particles of the protein-DNA complex, and a subsequent round cleaned up the dataset to retain 250,567 particles that had good signal-to-noise ratio (Supplementary Fig. 5). The selected particles were subjected to ab initio reconstruction (three classes; default parameters). The best class resulting from the ab initio reconstruction, consisting of 155,096 particles was then used as an input for non-uniform refinement (C2 symmetry; default parameters). The handedness of the map was inverted prior to a final round of non-uniform refinement (C2 symmetry, default parameters). Finally, local refinement was used to improve resolution resulting in a 3.9 Å map of the ClpC2/dsDNA complex with local resolution estimates ranging between 3.5 and 5.5 Å (Supplementary Fig. 6A). All resolution estimates were performed according to the gold standard criterion of independently refined maps (FSC = 0.143) with cryoSPARC. The FSC and orientation distribution plots are shown in Supplementary Figs. 6B, C, respectively. The final reconstruction contains density corresponding to the ClpC2 dimer and 53 base pairs DNA duplex (total mass of 85.9 kDa).

### Model building and refinement

The initial model of the ClpC2 dimer from *M. tuberculosis* was generated using AlphaFold 3^31,32^, while the DNA oligonucleotide was modelled using COOT^33^. The reference model was initially rigid-body fitted into the cryo-EM map for the ClpC2/dsDNA complex using UCSF Chimera^34^. The resulting model was subsequently rebuilt in COOT and subjected to real-space refinement in PHENIX^35^ using reference model restrains, protein secondary structure, side-chain rotamer, and Ramachandran restraints. The model was evaluated using the comprehensive validation tool MolProbity^36^ implemented in PHENIX. All visualizations of cryoEM maps and models were prepared using UCSF ChimeraX^37^. All data collection, refinement and validation statistics are summarized in Supplementary Table 1.

### Sequence alignments

Multiple sequence alignments were performed using Clustal Omega^38^ and displayed using Jalview^39^.

## Acknowledgements

We thank the Functional Genomics Center Zurich for mass spectrometry data acquisition and access to the Prometheus Panta instrument. We acknowledge the ETH Scientific Center for Optical and Electron Microscopy (ScopeM) for access to its facilities and thank its staff for technical support during cryo-EM data collection. We thank Marc Leibundgut for valuable advice and discussions throughout the structural analysis of this work. We are grateful to the Weber-Ban group members for their constructive feedback on the manuscript.

## Author contributions

IG and EWB conceived and planned the study. IG expressed and purified the proteins and performed all biochemical experiments. IG and CG conducted AUC experiments. CG analyzed the AUC data. IG generated the complex for cryo-EM analysis. IG and JR prepared and screened the EM grids. JR collected the EM data. IG and JR determined the cryo-EM structure. IG and EWB interpreted the data and wrote the manuscript. All authors revised the manuscript.

## Data and materials availability

The cryo-EM map was deposited in the Electron Microscopy Data Bank (EMDB) under the accession code EMD-59273 and the structural model was deposited in the Protein Data Bank (PDB) under the accession code 32YM. All other data needed to evaluate the conclusions in the paper are present in the paper and/or the Supplementary Materials.

