## Supplement for "Molecular mechanism of cyclomarin-sensing and transcriptional regulation by the mycobacterial proteostasis factor ClpC2"

*Corresponding author: Eilika Weber-Ban, eilika.weber@mol.biol.ethz.ch

### Supplementary Table 1 | Cryo-EM data collection parameters, refinement and validation statistics.

| **Data collection and processing** | **ClpC2/dsDNA complex**<br>(EMD-59273, PDB-32YM) |
| --- | --- |
| Detector | Gatan K3 |
| Acquisition mode | counting super-resolution |
| Nominal magnification | 130,000 |
| Voltage (kV) | 300 |
| Electron dose ($e^{-}/Å^{2}$) | 70 |
| Defocus range (μm) | -0.5 and -2.5 μm |
| Pixel size (Å) | 0.65 |
| Initial particle images (no.) | 1,409,227 |
| Final particle images (no.) | 154,975 |
| Symmetry imposed | C2 |
| Map sharpening *B* factor ($Å^{2}$) | -204.2 |
| Resolution (Å) (at FSC = 0.143) | 3.99 |
| Map resolution range (Å) | 3.5-5.5 |
| **Refinement statistics** | |
| *Model composition* | |
| Non-hydrogen atoms | 4115 |
| Protein residues | 438 |
| Nucleotide residues | 38 |
| *r.m.s deviations* | |
| Bond lengths (Å) | 0.004 |
| Bond angles (º) | 0.716 |
| **Validation statistics** | |
| *MolProbity* score | 1.21 |
| Rotamer outliers (%) | 0.00 |
| Clashscore, all atoms | 4.31 |
| *Ramachandran plot* | |
| Favored (%) | 98.14 |
| Allowed (%) | 1.86 |
| Outliers (%) | 0.0 |

### Supplementary Table 2 | Oligonucleotides used in this study.

| **Oligonucleotides used in EMSAs** | | |
|---|---|---|
| Name | Sequence (5′-3′) | Modifications |
| 53 nt ClpC2 operator DNA<br>*forward strand* | CAGCCAATCACGGTCGACACAATGCATAACG<br>TCAACCTACTGTTGACGTCATG | 5′-FAM |
| 53 nt ClpC2 operator DNA<br>*reverse strand* | CATGACGTCAACAGTAGGTTGACGTTATGCAT<br>TGTGTCGACCGTGATTGGCTG | - |
| **Oligonucleotides used for determination of the complex stoichiometry** | | |
| Name | Sequence (5′-3′) | Modifications |
| 32 nt ClpC2 operator DNA<br>*forward strand* | ATGCATAACGTCAACCTACTGTTGACGTCATG | - |
| 32 nt ClpC2 operator DNA<br>*reverse strand* | CATGACGTCAACAGTAGGTTGACGTTATGCAT | - |
| **Oligonucleotides used for cryo-EM sample preparation** | | |
| Name | Sequence (5′-3′) | Modifications |
| 53 nt ClpC2 operator DNA<br>*forward strand* | CAGCCAATCACGGTCGACACAATGCATAACG<br>TCAACCTACTGTTGACGTCATG | - |
| 53 nt ClpC2 operator DNA<br>*reverse strand* | CATGACGTCAACAGTAGGTTGACGTTATGCAT<br>TGTGTCGACCGTGATTGGCTG | - |

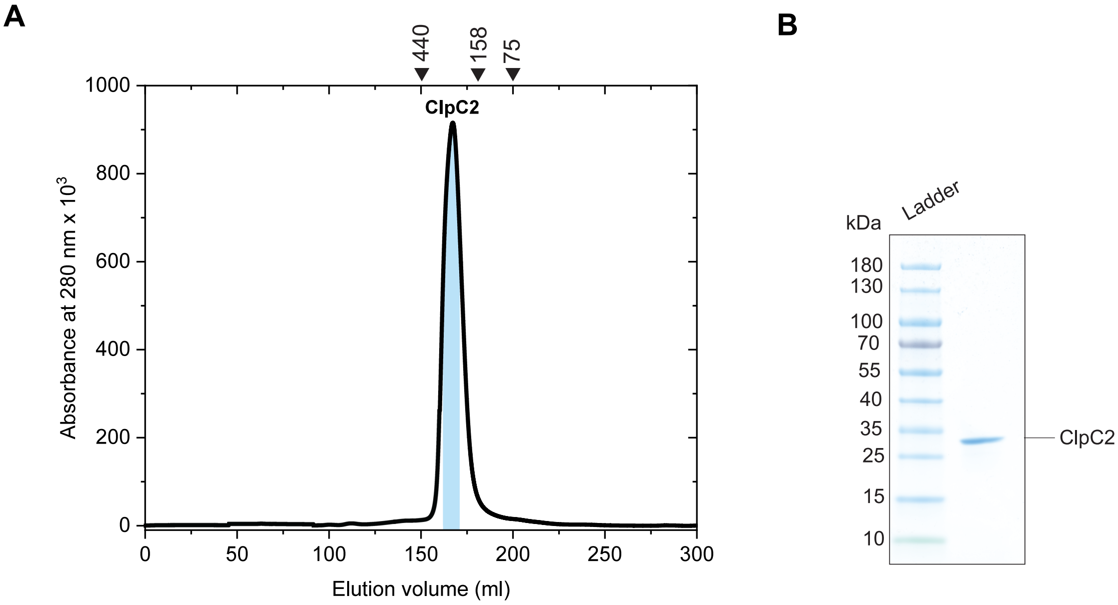


**Supplementary Figure 1. Purification of *M. tuberculosis* ClpC2. (A)** Size exclusion chromatogram of the final purification step performed on a Superdex 200 gel filtration column. **(B)** SDS-PAGE analysis showing the purity of *M. tuberculosis* ClpC2 following size exclusion chromatography. The purity of the shown protein preparation is indicative of at least three independent expression and purification experiments.

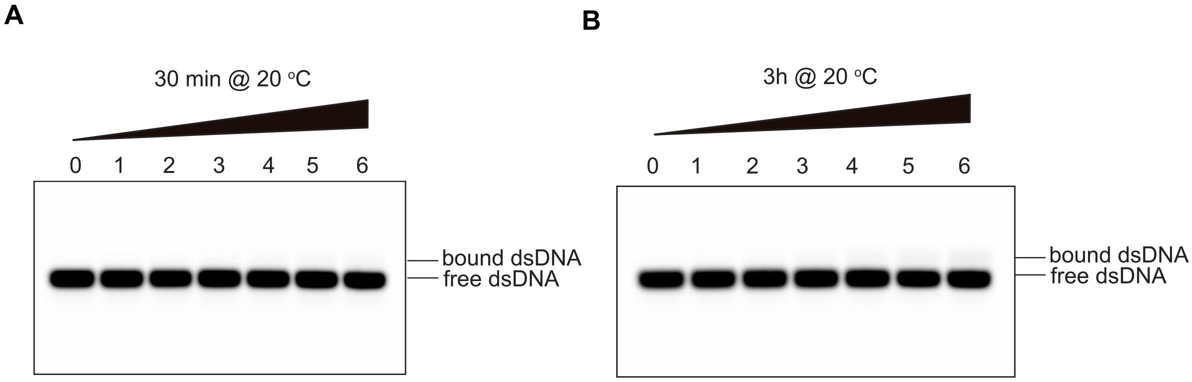


**Supplementary Figure 2. EMSA time course experiment at 20 $^{o}$C. (A, B)** Binding of ClpC2 to FAM-labelled DNA analyzed by EMSA after 30 min (A) or 3h (B) incubation at 20 $^{o}$C. ClpC2 was titrated against 1 μM fluorescently labelled 53 bp dsDNA. Data are representative of three independent experiments.

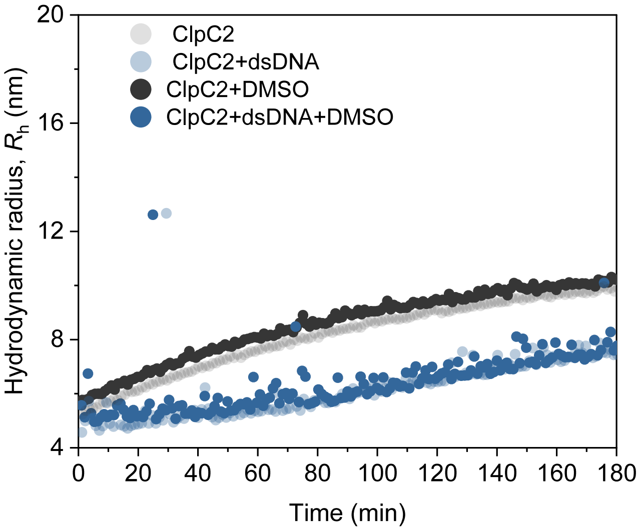


**Supplementary Figure 3.** Evolution of the hydrodynamic radius of ClpC2 monitored by dynamic light scattering during incubation at 37 ºC for 3h. DMSO controls for the protein-only sample (black), and the dsDNA-containing sample (dark blue) are overlayed with the corresponding non-DMSO samples for the protein-only sample (grey) and the dsDNA-containing sample (light blue). One representative trace is shown for each condition (n=3 and n=4 independent capillaries for DMSO and non-DMSO samples, respectively).

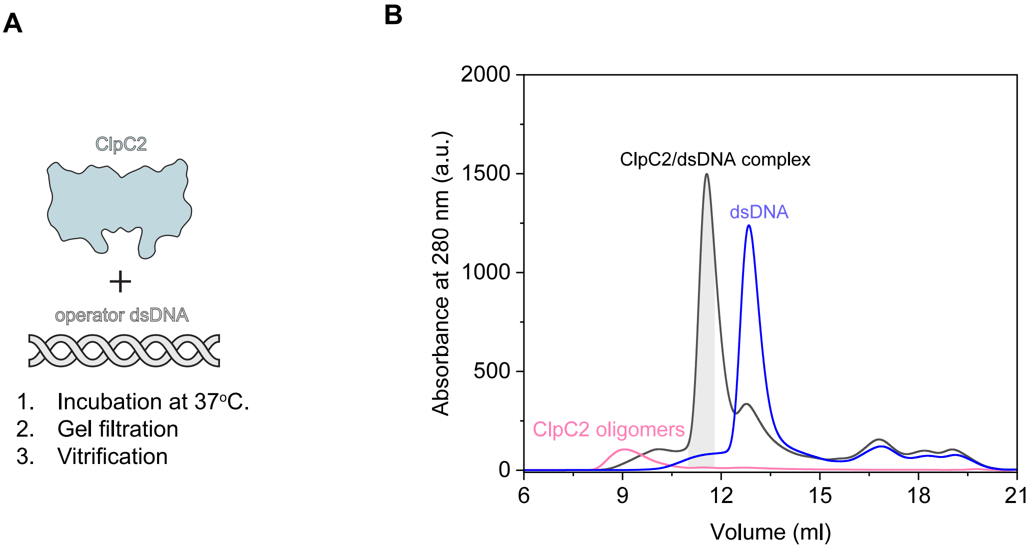


**Supplementary Figure 4. Cryo-EM sample preparation of the ClpC2/dsDNA complex. (A)** Cryo-EM sample preparation workflow. **(B)** Representative size exclusion chromatogram showing the purification of the ClpC2/dsDNA complex from ClpC2 oligomers and dsDNA. The shaded area indicates the fractions that were pooled and used for cryo-EM sample preparation. The elution profiles of free ClpC2, and free DNA after 3h incubation at 37 $^{o}$C are indicated in pink, and blue, respectively.

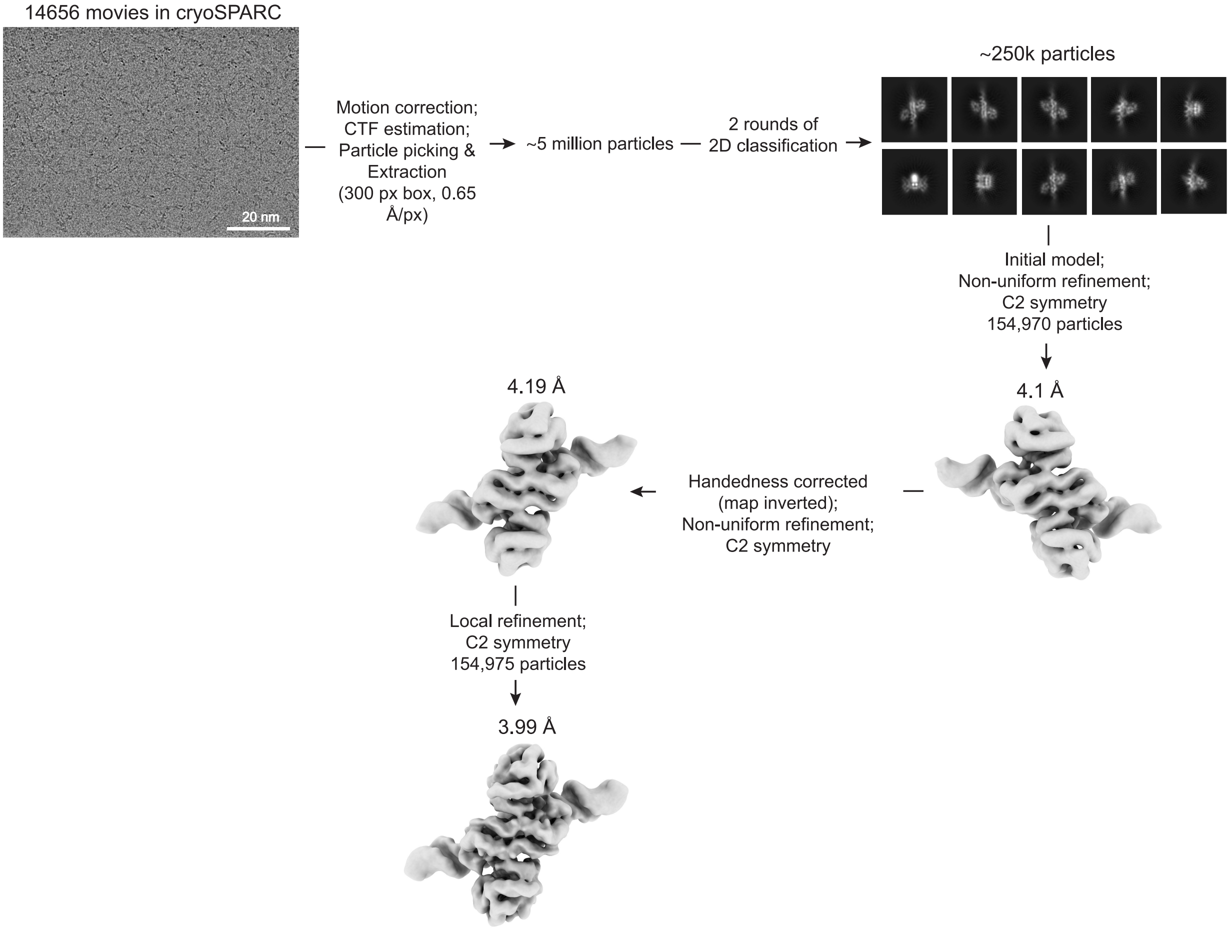



**Supplementary Figure 5. Cryo-EM data processing scheme for the ClpC2/dsDNA complex.** Following motion-correction, CTF estimation, and removal of poor-quality micrographs, particles were picked using the blob picker. The extracted particles were subjected to two rounds of 2D classification. The particles of the selected 2D class averaged were used for *ab-initio* model generation. The resulting ab-initio 3D model was then used as a reference in the non-uniform 3D refinement with C2 symmetry imposed. Following handedness correction, the particles were subjected to a final round of non-uniform 3D refinement using C2 symmetry. Finally, the particles were subjected to a local refinement with C2 symmetry imposed resulting in a final 3.9 Å reconstruction of the ClpC2/dsDNA complex.

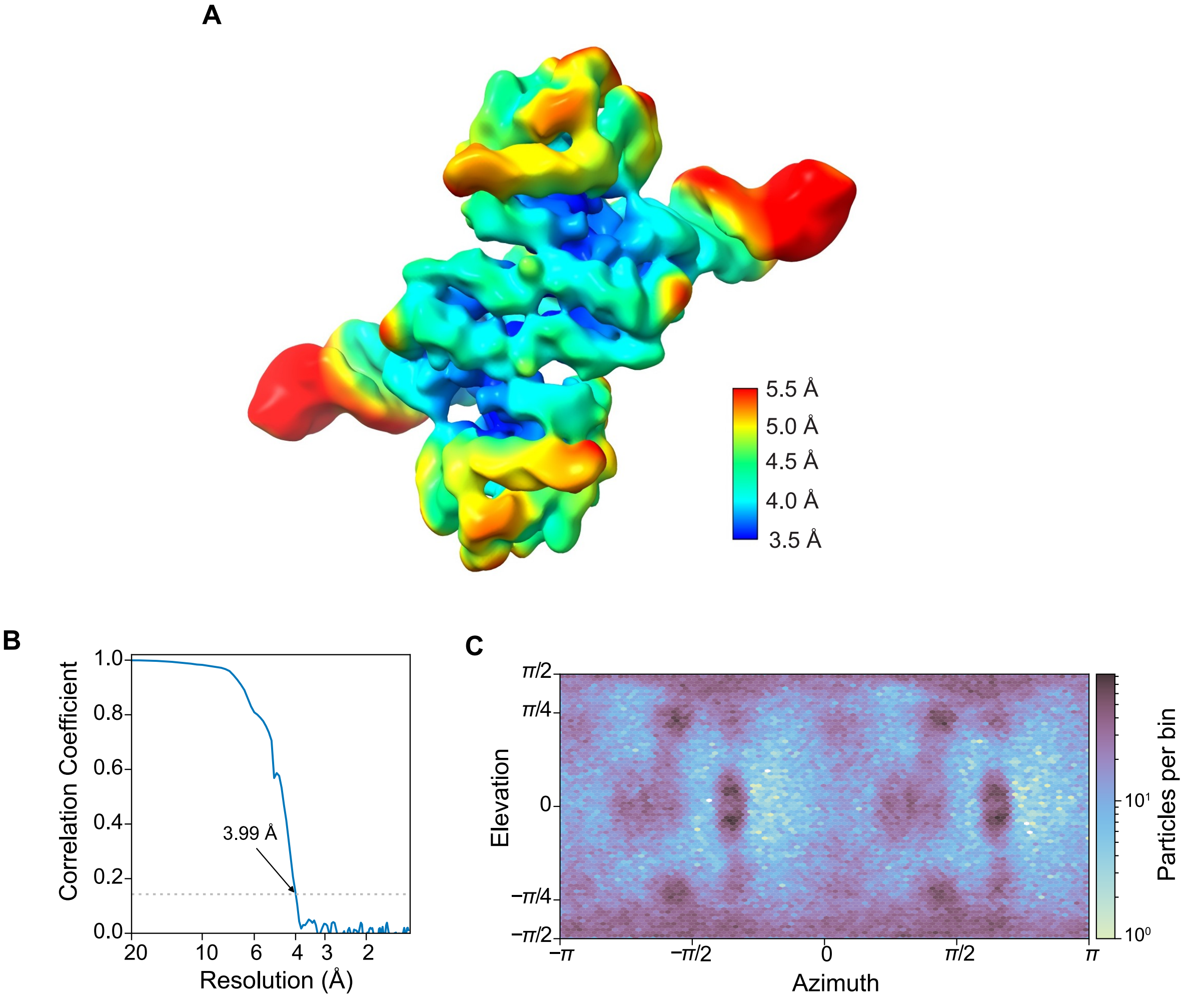


**Supplementary Figure 6. Supplementary data on the cryo-EM single-particle analysis of the ClpC2/dsDNA complex.** **(A)** Unsharpened map of the ClpC2/dsDNA complex coloured according to the local resolution estimated in cryoSPARC. The colour key shows the resolution range of the map in Å. **(B)** Fourier shell correlation (FSC) plot of the ClpC2/dsDNA complex indicating a resolution of 3.99 Å, as reported by the FSC = 0.143 cutoff. **(C)** Viewing direction distribution plot generated in cryoSPARC. The 2D heat map shows the orientation distribution of the particles contributing to the final reconstruction over azimuth and elevation.

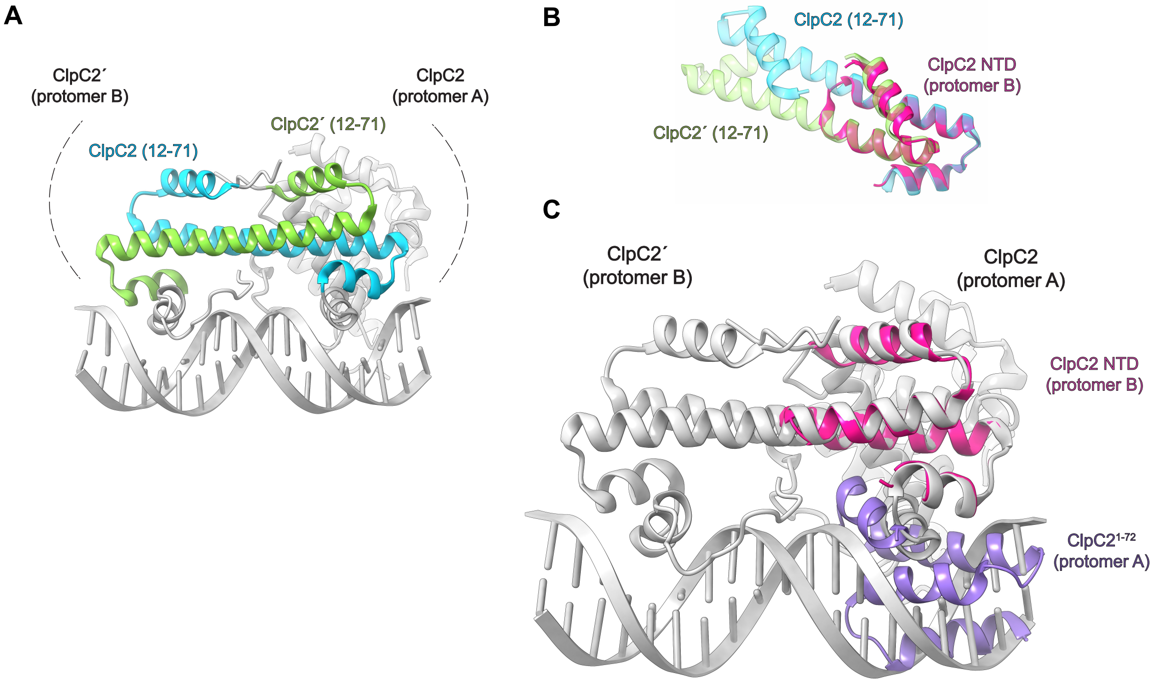


**Supplementary Figure 7. Comparison of the dimerization interface between the DNA-bound ClpC2 dimer and the apo N-terminal domain dimer. (A)** Cartoon representation of the ClpC2-dsDNA complex structure. Residues 12-71 are coloured in blue (ClpC2 protomer A) and green (ClpC2 protomer B). The C-terminal domain of protomer B has been excluded for clarity. **(B)** Superposition of one of the protomers obtained from the crystal structure of the ClpC2 N-terminal domain dimer [PDB ID: 8ADA] (shown in pink) with the corresponding residues (residues 12-71) from the cryo-EM structure of the ClpC2-dsDNA complex (N-terminal regions of individual protomers are shown in transparent blue, and transparent green) showing preservation of the local helical architecture. **(C)** Superposition of the ClpC2-N-terminal dimerization domain from the crystal structure (the individual protomers are shown in pink and purple) with the cryo-EM structure of the ClpC2-dsDNA complex. One of the protomers clashes with the duplex as positioned in the DNA-bound state of ClpC2. The C-terminal domain of protomer B has been excluded for clarity.

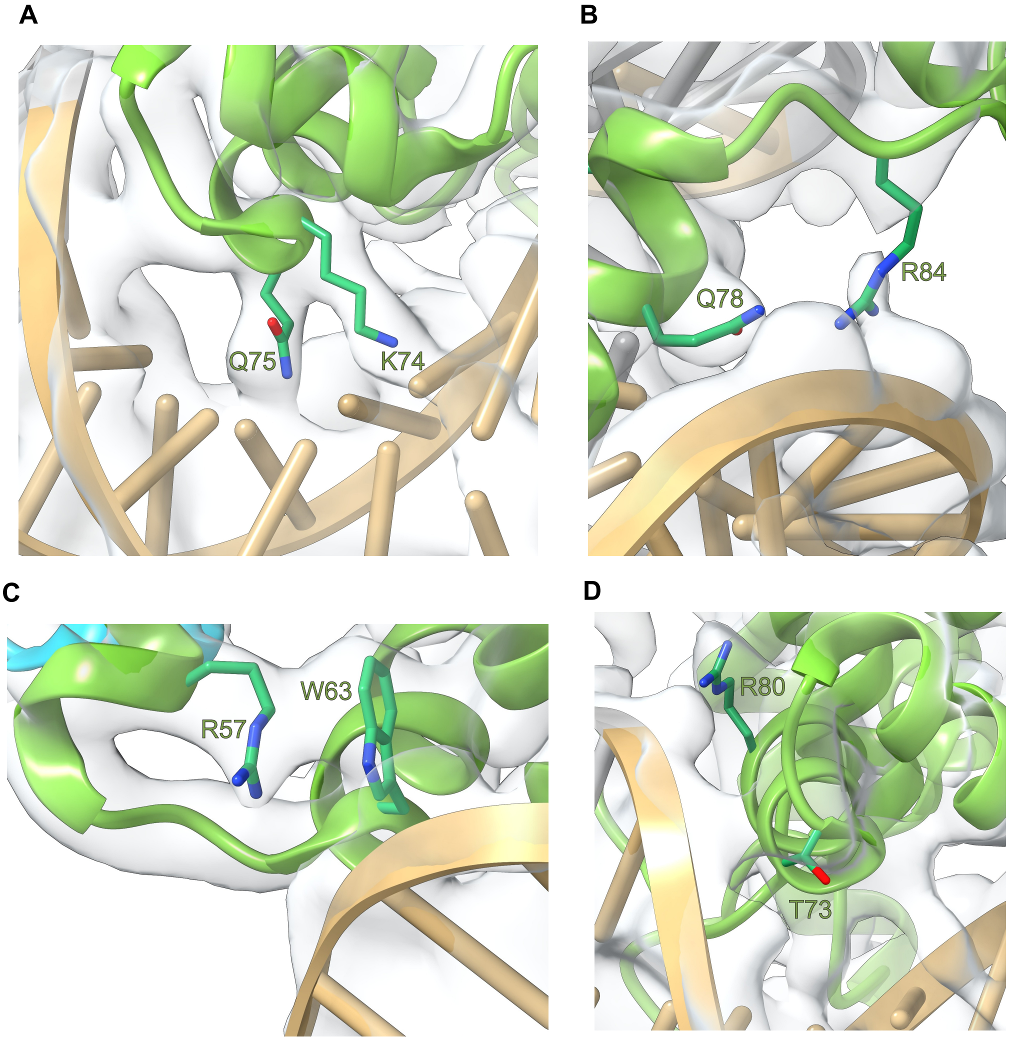


**Supplementary Figure 8. DNA-binding residues. (A-D)** Close-up views of the sidechain densities of the residues involved in DNA binding. Sidechains of putative DNA-binding residues are shown as sticks and coloured by element. The cryo-EM density is shown as a transparent isosurface.

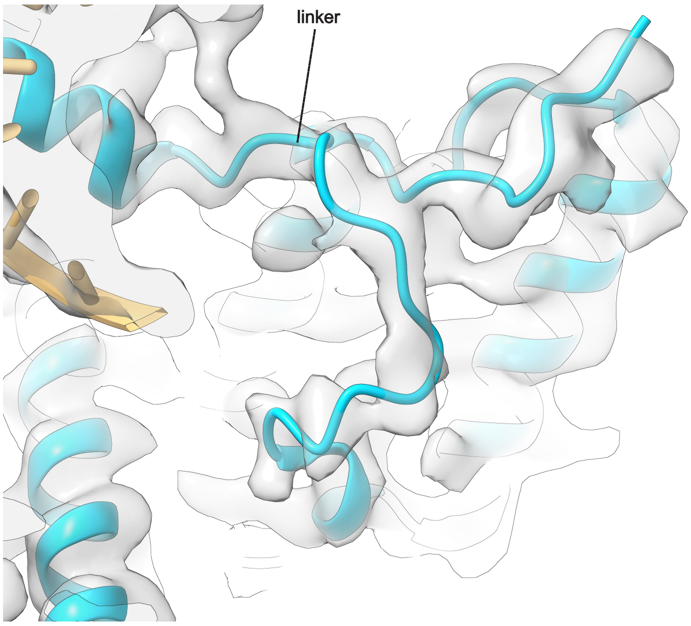


**Supplementary Figure 9. Density for the interdomain linker obstructing CymA-binding.** Close-up view of the interdomain linker obstructing CymA-binding. The linker backbone can be traced as shown by the grey cryoEM density.
